# First evidence for Umatilla virus circulation in the Netherlands

**DOI:** 10.64898/2026.12.17.774629

**Authors:** Tom van der Most, Hayley Cassidy, Michelle Schinkel, Megan A. Wallace, Jelmer Vroom, Rody Blom, Louie Krol, Constantianus J.M. Koenraadt, Maarten Schrama, Henk P. van der Jeugd, Marion P.G. Koopmans, Reina S. Sikkema, Erwin de Bruin, Bas B. Oude Munnink, Judith M.A. van den Brand, Pascal Miesen, Ronald P. van Rij

## Abstract

Viruses of the genus *Orbivirus* are non-enveloped, segmented double-stranded RNA viruses that are transmitted between a wide range of vertebrates by hematophagous arthropods, such as midges, mosquitoes and ticks. Among them, bluetongue virus and African horse sickness virus have been extensively studied as they cause disease and mortality in livestock. Umatilla virus (UMAV) was first isolated from a sample of *Culex pipiens* mosquitoes in 1969 in the USA and has since been isolated from various bird and mosquito species worldwide. However, it remains unclear where and to what extent UMAV circulates and which species are involved in its transmission in these areas. Here, we report the first detection and isolation of UMAV in the Netherlands. UMAV was isolated from two *Cx. pipiens* pools collected in the summer of 2020, and the full-length coding sequences of all ten viral genome segments were obtained for one isolate. Phylogenetic analyses indicated that all but one segment were most closely related to UMAV sequences detected in Germany in 2019. Only segment 5, encoding the tubule protein NS1, was more closely related to sequences from Japan and Australia, consistent with a reassortment event. During the same summer, UMAV was detected by RT-PCR in 18 additional pools of *Cx. pipiens* mosquitoes from multiple locations across the Netherlands and in a house sparrow *(Passer domesticus)* in the city of Lelystad. To investigate a potential association between UMAV infection and avian mortality, we also tested birds found dead during the summer and autumn of 2020, but none tested positive for UMAV. The widespread presence of UMAV in mosquitoes and its detection in a resident bird species provide evidence for UMAV circulation in the Netherlands.

## Introduction

Arboviruses (*<u>ar</u>*thropod-*<u>bo</u>*rne viruses) are transmitted by hematophagous arthropods and include important human pathogens, such as dengue virus, chikungunya virus, Zika virus and West Nile virus, as well as viruses causing disease in livestock. Of the latter, several belong to the genus *Orbivirus* (family *Sedoreoviridae)*, including African horse sickness virus, bluetongue virus and epizootic hemorrhagic disease virus, all of which impose a substantial economic burden *(Jiménez-Cabello et al., 2023; Joubair et al., 2026; Pitchers et al., 2024)*. Orbivirus genomes consist of ten double-stranded RNA segments, numbered 1–10 in descending order of molecular mass, encoding seven structural proteins (VP1–VP7) and five non-structural proteins (NS1–NS5) *(Matthijnssens et al., 2022)*. The small NS4 and NS5 proteins are expressed from alternative reading frames on segments 9 and 10, respectively *(Matthijnssens et al., 2022)*. Orbiviruses are transmitted by midges of the genus *Culicoides*, phlebotomine sandflies, mosquitoes and ticks and can infect a wide range of vertebrates, including ruminants, equids, birds, bats, marsupials, primates and humans *(Attoui & Mohd Jaafar, 2015; Matthijnssens et al., 2022)*.

Umatilla virus (UMAV; species *Orbivirus umatillaense*) was first isolated from a pool of *Culex pipiens* mosquitoes caught in 1969 in Umatilla county, Oregon, USA, and was later also isolated from a house sparrow *(Passer domesticus)* sample collected in 1967 in Texas, USA *(Centers for Disease Control and Prevention).* The virus is related to Llano Seco virus isolated from *Culex tarsalis* in California in 1971, Netivot virus isolated from *Cx. pipiens* in Israel in 1982, and Minnal virus isolated from *Cx. vishnui* in India in 1956 *(Centers for Disease Control and Prevention; Tesh et al., 1986; Zeller et al., 1989)*, which together represent the four currently recognized UMAV serotypes *(Matthijnssens et al., 2022)*. Stretch Lagoon orbivirus (SLOV) and Koyama Hill virus have subsequently also been assigned to the virus species *(Belaganahalli et al., 2011; Cowled et al., 2009; Ejiri et al., 2014)*. UMAV has been isolated from several bird species *(Barros et al., 2024; Mirolo et al., 2024; Santos et al., 2021)* and mosquitoes from the genera *Aedes/Ochlerotatus (Jansen et al., 2009; Tangudu et al., 2019)* and *Culex* from countries in North America, South America, Europe, Asia and Australia *(Centers for Disease Control and Prevention; Cowled et al., 2009; Ejiri et al., 2014; Yang et al., 2023)*. UMAV RNA has additionally been detected in several other bird and mosquito samples *(Batovska et al., 2022; Santos et al., 2021)*, and the sera of some horses, donkeys, goats and wild pheasants have been found to contain low-titer neutralizing antibodies *(Cowled et al., 2009; Mirolo et al., 2024)*. Despite UMAV detections across a broad geographical range, it remains largely unclear where and to what extent the virus circulates, and which bird and mosquito species are involved in local transmission. Assessing and characterizing local circulation requires concurrent sampling of mosquitoes and birds across multiple sites and provides insights into the ecology of UMAV.

In this study, we investigated the presence of UMAV in mosquitoes and birds in the Netherlands in 2020. UMAV was isolated from two pools of *Cx. pipiens* and the full-length coding sequences of all ten genome segments were obtained for one isolate. Phylogenetic analyses of the ten genome segments indicated that our isolate was most closely related to viruses detected in Germany in 2019. An exception was the segment encoding the NS1 tubule protein, which was more closely related to viral sequences from Japan and Australia, consistent with a past reassortment event. UMAV was additionally detected in 18 pools of *Cx. pipiens* mosquitoes across the Netherlands and in a throat swab from a live house sparrow in the summer of 2020. To investigate a potential association between UMAV infection and bird mortality, we also tested liver samples of 48 birds found dead during the summer and autumn of 2020, but none tested positive for the virus. Our data indicate that UMAV circulated in the Netherlands during the summer of 2020.

## Results

### Umatilla virus isolation from *Culex pipiens* in the Netherlands

In an attempt to isolate viruses from mosquitoes in the Netherlands, we incubated RNA interference-deficient *Aedes albopictus* C6/36 cells with homogenates of *Cx. pipiens* mosquitoes caught in the regions of Utrecht *(Krol et al., 2023; Sikkema et al., 2020)* and Wageningen *(van der Most et al., 2026)* in the Netherlands during the summer of 2020. The homogenate from five of the nine mosquito pools caused cytopathic effect (CPE) across multiple medium passages, indicative of an infectious biological agent. RNA was extracted from the culture media and sequenced using Nanopore technology *(van der Most et al., 2026)*. The culture medium of two pools, one from each collection site, contained sequences most closely related to UMAV. From the virus isolate of Wageningen, we acquired sequences spanning the majority of segments 1 (VP1, encoding the RNA-dependent RNA polymerase (RdRP); coverage = 89.9%) and 2 (VP2, outer capsid; coverage = 91.6%), and partial sequences for segments 3–6 (coverage = 31–57%), each most closely related (92–98% nt identity) to a virus classified as UMAV. In contrast, only short reads (< 150 bp) were obtained from the virus isolate from Utrecht. The presence of UMAV in both mosquito pools was confirmed using RT-PCR (Supplementary Figure S1A).

Both UMAV cultures also contained insect-specific viruses, namely Negev virus (NEGV) and alphamesonivirus 1 (AMV1), whose characterization will be reported elsewhere *(van der Most et al., 2026)*. We therefore performed serial dilutions on C6/36 cells to obtain pure UMAV stocks. Although we were unable to obtain a pure stock from the Utrecht isolate, we obtained a high titer stock (3.16 x 10^9^ TCID_50_/ml) of the Wageningen isolate (from here on referred to as UMAV_WG2020) devoid of contaminating NEGV (Supplementary Figure S1B). While a very faint band for AMV1 could still be observed on gel with conventional RT-PCR (Supplementary Figure S1B), neither Nanopore sequencing nor transmission electron microscopy (TEM) provided evidence for viral contamination in the UMAV_WG2020 stock. TEM images of the virus stock revealed morphologically uniform virus particles with a spherical to hexagonal shape, indicative of a non-enveloped virus (Figure 1A). Particle diameters ranged from 55 to 70 nm, in agreement with previous observations for UMAV *(Ejiri et al. 2014)*.

**Figure 1:**
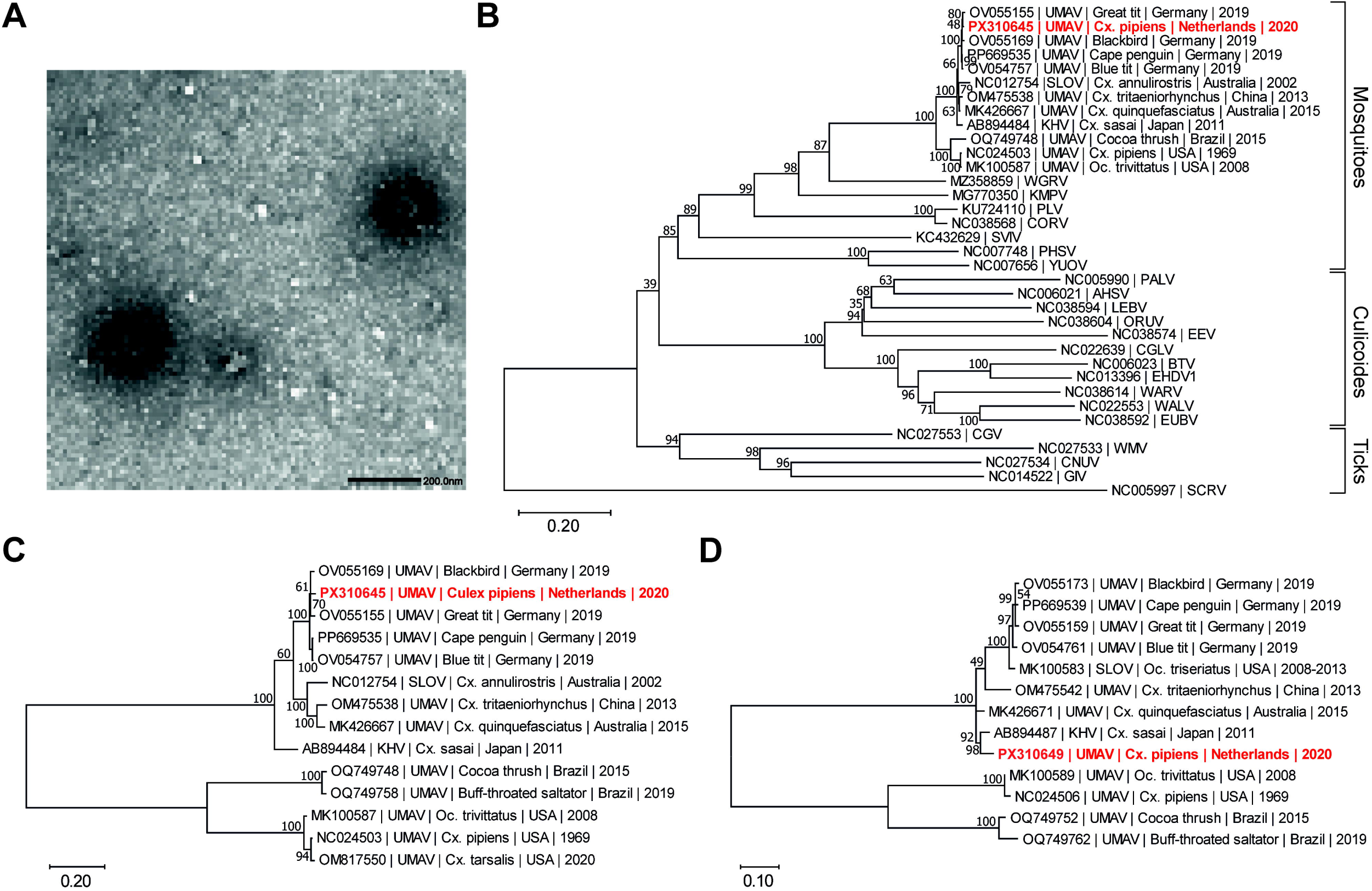
Isolation and phylogenetic analysis of UMAV from the Netherlands. **A)** Transmission electron microscopy image of negatively stained UMAV_WG2020 isolate under 30,000x magnification. **B)** Maximum likelihood phylogenetic tree of the VP1 amino acid sequence from UMAV and other orbiviruses. The main vector species are indicated on the right. **C–D)** Maximum likelihood tree of the nucleotide sequences of UMAV VP1 (C) and NS1 (D). The UMAV sequence described in this study is indicated in red font. Numbers indicate bootstrap support values for the associated nodes based on 500 repetitions, and the scalebars indicate the number of substitutions per site for the branch lengths. Cx, *Culex*; Oc, *Ochlerotatus*.

### Complete genome sequencing and phylogenetic analyses

Nanopore sequencing of the UMAV_WG2020 isolate yielded near full-length sequences for all ten genome segments, encompassing the complete coding regions of the seven structural (VP1–VP7) and five non-structural (NS1–NS5) proteins (GenBank accession numbers PX310645–PX310654). A phylogenetic tree of VP1 (RdRP) amino acid sequences clustered all orbiviruses in monophyletic clades according to their proposed main vector (ticks, mosquitoes and midges) with bootstrap values (BSP) of 85–100% (Figure 1B), as reported previously *(Barros et al., 2024; Yang et al., 2023)*. Within the larger mosquito-borne orbivirus clade, UMAV_WG2020 VP1 clustered with all other UMAV sequences (BSP = 100) (Figure 1B). We next compared the sequences of the ten major viral proteins (VP1–VP7, NS1–NS3) of UMAV_WG2020 with those of other UMAV sequences and made phylogenetic trees using maximum likelihood (Figure 1C, D; Supplementary Figure S2). Nucleotide and amino acid identity scores of VP1 (> 75% nt, > 89% aa) and VP3/T2 (> 77% nt; > 94% aa) proteins were higher than the ICTV species demarcation criteria (VP1 78% aa, T2 76% nt and 83% aa) (Supplementary Table S1), indicating that UMAV_WG2020 is a virus of the species *Orbivirus umatillaense* (Matthijnssens et al., 2022).

For nine of the ten analyzed UMAV proteins, the phylogenetic tree showed clustering according to the geographical distribution of the sequences, with the outer capsid protein OCP1 being the exception. Sequences generally clustered into two clades, one comprising sequences from Europe, Asia, and Australia and the other comprising sequences from Brazil and the USA (Figure 1C, D; Supplementary Figure S2). The only exception was SLOV from the USA, which clustered with the Eurasian sequences for all four available protein sequences. Within the Eurasian clade, UMAV_WG2020 formed monophyletic subclades with four sequences from Germany for VP1 (RdRP; BSP = 100), T2 (inner core protein; BSP = 97), VP4 (capping protein; BSP = 100), VP6 (helicase; BSP = 56), VP7 (outer core protein; BSP = 100), NS2 (matrix protein; BSP = 97) and NS3 (membrane glycoprotein; BSP = 100). However, bootstrap support was low for VP6 and the VP7 subclade also included the SLOV sequence from the USA (Supplementary Figure S2). The clustering and overall high sequence similarity between UMAV_WG2020 and viruses from Germany across seven out of the ten proteins (91–99% nt; 96–100% aa; Supplementary Table S1) are consistent with their geographic and temporal proximity, both (2019–2020) *(Mirolo et al., 2024; Santos et al., 2021)*, and suggest that these viruses share a recent common ancestor.

For the outer capsid proteins OCP1 and VP5, viruses from the Netherlands and Germany did not all cluster together (Supplementary Figure S2). UMAV_WG2020 clustered with one German sequence for OCP1 (BSP = 100) and two German sequences for VP5 (BSP = 100) (Supplementary Figure S2), in both cases including an isolate from the liver of a blackbird *(Turdus merula)* from Mecklenburg in the north of Germany *(Santos et al., 2021)*. In addition, OCP1 sequence similarity between UMAV_WG2020 and the blackbird isolate was markedly higher (93.84% nt; 96.47% aa) than for all other pairwise comparisons (52–72% nt; 46–79% aa), including those between UMAV_WG2020 and the other viruses identified in Germany (52–60% nt; 46–58% aa; Supplementary Table S1), suggesting that these two viruses are particularly closely related. OCP1 is the main antigen for neutralizing antibodies of several orbiviruses *(Burrage et al., 1993; Joubair et al., 2026; Martínez-Castillo et al., 2026; Matthijnssens et al., 2022; Mertens et al., 1989)*, which may explain the high sequence variability of UMAV OCP1.

Unexpectedly, the NS1 tubule protein of UMAV_WG2020 clustered with high bootstrap support (BSP = 92) with sequences derived from *Culex* mosquitoes from Japan (95.14% nt; 98.57% aa identity) and Australia (94.42% nt; 98.93% aa), rather than with sequences from Germany, including the blackbird-derived sequence (Figure 1D). This close phylogenetic relationship was observed only for NS1 (Supplementary Figure S2; Supplementary Table S1). Despite high sequence depth (mean read coverage per nucleotide: 129), no evidence of a second, contaminating variant was found for the NS1 genome segment. Our results are therefore consistent with a past reassortment event between two divergent ancestral viruses that resulted in the exchange of the NS1 genome segment. In agreement, genome segment reassortments are a common feature of viruses in the family *Sedoreoviridae*, including the genus *Orbivirus (Matthijnssens et al., 2022)*. In addition, we observed several deletions (≤ 60 nt) in the 3’ untranslated region (UTR) of segment 5 (NS1) and segment 3 (OCP1) in UMAV_WG2020 and other sequences from Europe, Asia, Australia and South America, consistent with previous reports *(Ejiri et al., 2014; Santos et al., 2021)*. Overall, our phylogenetic analyses indicate a close relationship between UMAV_WG2020 and viruses identified in Germany, while revealing sequence divergence in the outer capsid proteins and suggesting a past reassortment event of the NS1 genome segment.

### Widespread detection of Umatilla virus in Culex mosquitoes in the Netherlands in 2020

To investigate the prevalence of UMAV, we screened additional pools of *Cx. pipiens* collected from fifteen locations across the Netherlands during the summer of 2020 by RT-PCR (Figure 2A; Supplementary Table S2). PCR primer sets were designed to amplify all known sequences of the species *Orbivirus umatillaense*, but not other mosquito-borne orbiviruses. UMAV was detected in 18 of 128 mosquito pools across nine of the fifteen locations (Figure 2B), indicating widespread circulation across the country with a minimum infection rate (MIR) of 15.75 per 1000 mosquitoes. Based on these data, we estimated an overall UMAV infection 1.7% in mosquitoes (1.0–2.6% 2-log likelihood bounds). Notably, UMAV-positive mosquito pools were not uniformly distributed among sampling sites (Figure 2B; Supplementary Figure S3). At the Wageningen sampling site, six of the ten pools collected over a seven-week period tested positive for UMAV, accounting for one-third of overall UMAV-positive pools identified in this study (Supplementary Table S2).

**Figure 2:**
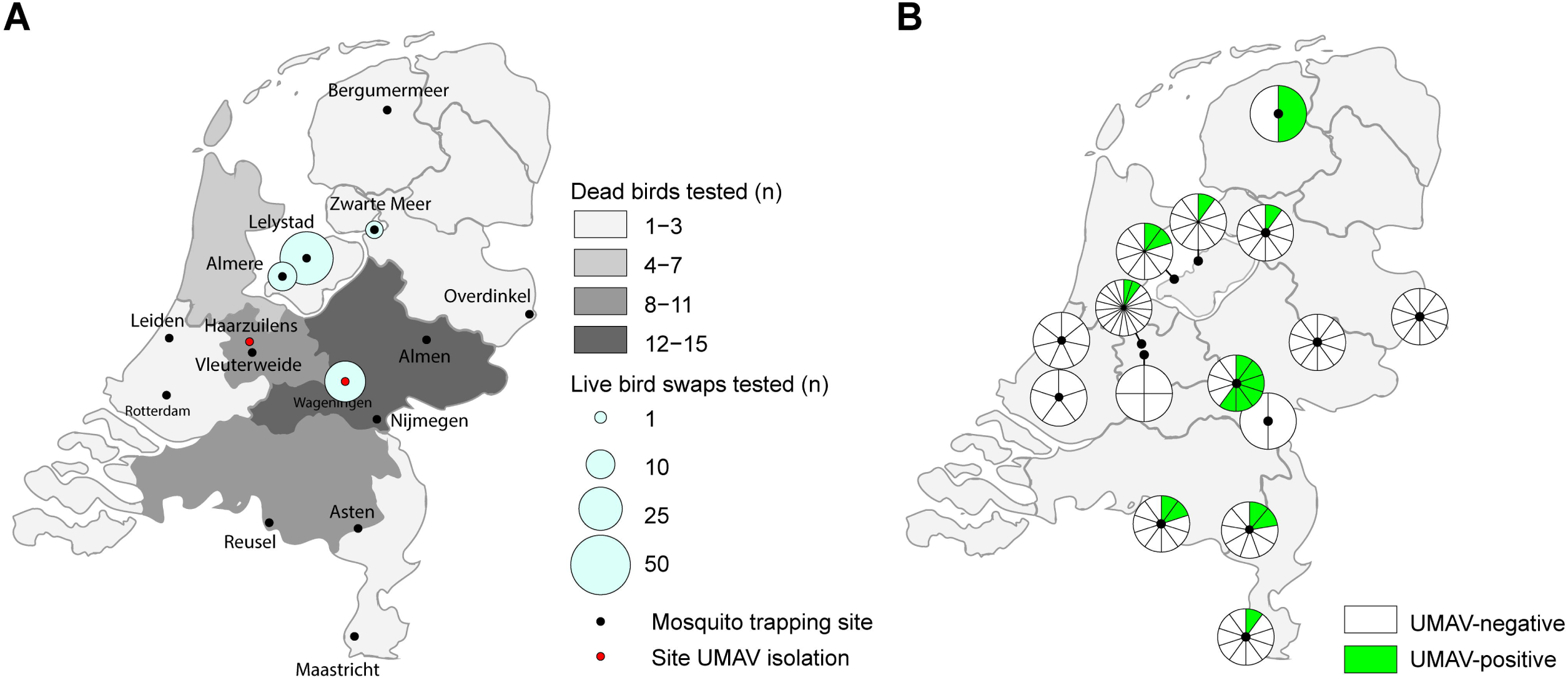
UMAV sampling in mosquitoes and birds across the Netherlands. **A)** Overview of the mosquito, bird swab, and dead bird sampling sites across the Netherlands in 2020. Adult *Cx. pipiens* were captured at fifteen mosquito trapping sites. Blue circles indicate the four wild bird capture locations in the vicinity of mosquito trapping sites. The size of the circle corresponds to the number of live bird swabs screened for UMAV. Dutch provinces are colored based on the number of livers from dead birds that were tested for UMAV. **B)** Presence of UMAV in mosquito pools. Each slice in the pie charts represents a mosquito pool screened for UMAV, with green slices indicating UMAV-positive samples.

### Umatilla virus detection in a house sparrow

As UMAV is expected to circulate between bird and mosquito hosts, we also tested throat and cloaca swabs from live, free-ranging birds that were caught in four of the nine locations with UMAV-positive mosquito pools during the same time period (Figure 2A; Table 1; Supplementary Table S4). The majority of birds belonged to species (37 house sparrows, 11 common blackbirds) or genera (17 song thrushes; *Turdus*) in which UMAV had previously been detected *(Barros et al., 2024; Centers for Disease Control and Prevention; Santos et al., 2021)*. Of the 74 samples tested, a throat swab from one house sparrow caught in Lelystad in early August 2020 was tested positive for UMAV RNA (Table 1). We verified this result using three additional PCR primer pairs targeting the RdRP followed by Sanger sequencing (Supplementary Figure S4). Intriguingly, we obtained PCR products with all three primer sets designed to amplify all UMAV sequences, but not with the primer set designed for UMAV_WG2020. Sanger sequencing indicated that the house sparrow sequences (covering a total of 532 non-overlapping nucleotide positions) shared between 97–98% nt identity with the corresponding UMAV_WG2020 sequences (Supplementary Figure S4B), confirming the presence of UMAV in the sample. Notably, the house sparrow sequences were identical to, or differed by only one nucleotide from two sequences from Germany and clustered with these two sequences in a phylogenetic tree (Supplementary Figure S4C).

**Table 1.** UMAV testing in live birds and mosquitoes at bird capture sites.

| **Location** | **Species<br>(Common name)** | **Species<br>(Latin name)** | **Number tested** | **Number positive** | **Weeks tested** | **Weeks positive** |
|---|---|---|---|---|---|---|
| Almere | House sparrow | *Passer domesticus* | 5 | 0 | 35–36 | - |
|  | Song thrush | *Turdus philomelos* | 5 | 0 | 29–38 | - |
|  | Common house mosquito | *Culex pipiens* | 10 | 2 | 29–36 | 29 and 34 |
| Zwarte Meer | Common blackbird | *Turdus merula* | 1 | 0 | 40 | - |
|  | Song thrush | *Turdus philomelos* | 2 | 0 | 26 and 40 | - |
|  | Common house mosquito | *Culex pipiens* | 10 | 1 | 31 | 31 |
| Lelystad | House sparrow | *Passer domesticus* | 32 | 1 | 23–37 | 32 |
|  | Common blackbird | *Turdus merula* | 3 | 0 | 23 and 39 | - |
|  | Song thrush | *Turdus philomelos* | 4 | 0 | 38–39 | - |
|  | Common house mosquito | *Culex pipiens* | 10 | 1 | 28–34 | 28 |
| Wageningen | Common blackbird | *Turdus merula* | 7 | 0 | 28 and 31 | - |
|  | Dunnock | *Prunella modularis* | 1 | 0 | 28 | - |
|  | Eurasian blackcap | *Sylvia atricapilla* | 7 | 0 | 28 and 31 | - |
|  | European pied flycatcher | *Ficedula hypoleuca* | 1 | 0 | 31 | - |
|  | Song thrush | *Turdus philomelos* | 6 | 0 | 28 and 31 | - |
|  | Common house mosquito | *Culex pipiens* | 10 | 6 | 28–35 | 28–34 |

Although UMAV has previously been isolated or detected in multiple bird species *(Barros et al., 2024; Mirolo et al., 2024; Santos et al., 2021)*, it is unclear whether infection can result in disease and mortality. To investigate a possible association with avian mortality, we screened liver samples from 48 passerine birds found dead and submitted to the Dutch Wildlife Health Centre through citizen science efforts between May and December 2020 for UMAV (Supplementary Table S5). The liver was selected because UMAV has previously been isolated from liver tissue of a blackbird *(Santos et al., 2021)*. The samples comprised 15 blackbirds (*Turdus merula*) and 6 house sparrows (*Passer domesticus*), two species from which UMAV had previously been isolated *(Centers for Disease Control and Prevention; Santos et al., 2021)*, as well as 11 birds belonging to other species within these genera and 16 additional passerine birds (Supplementary Table S5). However, UMAV was not detected in any of the liver samples from the 48 birds tested.

## Discussion

UMAV is a mosquito-borne arbovirus whose ecology remains poorly understood, including its geographical distribution, the species involved in its transmission cycle, and the impact of infection on its hosts. In this study, we report the first detection of UMAV in the Netherlands, making it the fourth mosquito-borne arbovirus to be detected in the country *(Münger et al., 2025; Rijks et al., 2016; Sikkema et al., 2020; Streng et al., 2025)*. The virus was widely distributed in mosquitoes across the country during the summer of 2020 and was also detected in a live house sparrow during this period. We successfully isolated the virus from two pools of *Cx. pipiens* mosquitoes and obtained the full-length coding sequences of all ten genome segments from one of the isolates.

Although UMAV has been detected in multiple regions worldwide, evidence for sustained local circulation remains limited. The detection of UMAV in *Cx. pipiens* at multiple locations across the Netherlands, together with its concurrent detection in a house sparrow, a resident bird species, suggests that UMAV circulated locally in 2020. However, it remains unclear whether the virus was recently introduced or has been maintained enzootically in the Netherlands for a longer time. Previous surveillance efforts for mosquito-borne viruses in birds and mosquitoes in the Netherlands primarily targeted orthoflaviviruses (Usutu virus and West Nile virus) and alphaviruses (Sindbis virus) *(Münger et al., 2025; Reusken et al., 2011; Rijks et al., 2016; Sikkema et al., 2020; Streng et al., 2025)* or focused on a different mosquito species *(Abbo et al., 2023)*, which would have missed ongoing UMAV circulation.

UMAV was detected in sixteen birds across six federal states in Germany in 2019 and 2020, with four strains identified *(Mirolo et al., 2024; Santos et al., 2021)*. Our phylogenetic analyses, particularly the high sequence identity of the highly variable OCP1 protein with a UMAV sequence from northern Germany in 2019, indicate a close relationship between our mosquito-derived UMAV_WG2020 isolate and viruses circulating contemporaneously in Germany. However, UMAV_WG2020 was less closely related to these viruses for NS1, indicating that their genetic relationship was not consistent across the genome and suggesting that reassortment with another UMAV strain may have occurred. The observed differences between the house sparrow UMAV sequence from Lelystad, covering 532 bp of the VP1 gene, and UMAV_WG2020 suggest genetic variation in UMAV in the Netherlands. However, it is currently unclear whether this variation reflects multiple independent introductions or local evolution of the virus, either within one or across several transmission seasons.

The involvement of both birds and mosquitoes in the transmission cycle of UMAV is underpinned by its isolation or RT-PCR detection in at least eight bird species *(Barros et al., 2024; Centers for Disease Control and Prevention; Mirolo et al., 2024; Santos et al., 2021)* and seven mosquito species *(Centers for Disease Control and Prevention; Cowled et al., 2009; Ejiri et al., 2014; Jansen et al., 2009; Tangudu et al., 2019; Yang et al., 2023),* including the data from this study. However, extensive testing for UMAV, particularly in bird samples *(Santos et al., 2021)*, has so far been infrequent, and it therefore remains unclear which bird and mosquito species are the main drivers of enzootic transmission in any region. *Culex pipiens* is among the most abundant and widespread mosquito species in the Netherlands *(Abourashed et al., 2025; Blom et al., 2026; Ibañez-Justicia et al., 2015; Krol et al., 2023)* and is considered the main vector for local enzootic transmission of Usutu virus and West Nile virus between birds and mosquitoes *(Münger et al., 2025; Rijks et al., 2016; Sikkema et al., 2020)*. Our detection of UMAV in a total of twenty *Cx. pipiens* pools (14.6% out of 137; including pools tested with culture-based isolation), with an estimated overall prevalence of 1.7%, suggests that this mosquito species plays a key role in UMAV transmission in the Netherlands as well. It remains unclear, however, which birds are the key amplification hosts in the Netherlands. House sparrows seem to be susceptible hosts, as UMAV had also been isolated from the same species in the USA in 1967 *(Centers for Disease Control and Prevention)*. The limited data available in the literature also suggest the involvement of thrushes of the genus *Turdus*, supported by the detection of UMAV in eight common blackbirds and one song thrush *(Turdus philomelos)* in Germany in 2019–2020 *(Barros et al., 2024; Santos et al., 2021)*. Although common blackbirds and song thrushes are both widespread breeding birds in the Netherlands, we were unable to detect UMAV in any of the fifty samples of these two species across the live-bird and dead-bird screening (Supplementary Table S4, S5).

Although virus isolation and RT-PCR detections indicate that UMAV circulates primarily between birds and mosquitoes, findings from *in vitro* infection studies and serological surveys provide conflicting evidence regarding its potential vertebrate host range. Netivot virus (an UMAV serotype) and two other UMAV isolates have been reported to replicate and cause CPE in African green monkey-derived Vero cells *(Tesh et al., 1986)* and in (a subclone of) hamster-derived BHK-21 cells *(Belaganahalli et al., 2011; Cowled et al., 2009)*. However, recent studies with four different UMAV isolates reported a lack of replication or CPE in several vertebrate cell lines including Vero and BHK-21 cells *(Barros et al., 2024; Ejiri et al., 2014; Santos et al., 2021; Tangudu et al., 2019; Yang et al., 2023)*. Although further study is required to understand these differences, these findings suggest that some UMAV isolates may infect a wider range of vertebrates. In addition, sera of donkeys and, to a lesser extent, horses and goats in Australia had the ability to neutralize SLOV *(Cowled et al., 2009)*, and human sera were reported to neutralize Minnal virus *(Dandawate & Shope, 1975)*, both indicative of UMAV exposure to vertebrates besides birds. However, given the low serum titers against SLOV in all animals tested *(Cowled et al., 2009)* and the uncertain genetic relatedness between Minnal virus and UMAV, it cannot be excluded that these findings reflect cross-reactivity with other orbiviruses. Minnal virus, together with Netivot virus, Llano Seco virus and UMAV, are considered the four serotypes of UMAV *(Matthijnssens et al., 2022)*, ostensibly based on cross-reactivity of the four initial isolates in immunofluorescence and complement fixation assays *(Tesh et al., 1986; Zeller et al., 1989)*. However, sequence information for Netivot virus, Minnal virus and Llano Seco virus is lacking and initial experimental infection studies found qualitative differences (see description below) between these viruses *(Centers for Disease Control and Prevention; Tesh et al., 1986)*, suggesting that these viruses may be more distantly related to UMAV. Therefore, there is currently no evidence to support the inclusion of other vertebrates in the transmission cycle of UMAV.

Evidence that UMAV infection results in disease or mortality in birds remains limited. Despite widespread UMAV circulation in *Cx. pipiens* mosquitoes across the country during the study period, we did not detect UMAV in any of the submitted dead birds, although the sample size was limited. In contrast, UMAV was associated with the death of a zoo-kept Cape penguin with mild to moderate hepatitis in Germany *(Mirolo et al., 2024)*. In the affected penguin, the virus was detected with FISH and PCR in several organs, with the liver and small intestinal cells showing mild necrosis *(Mirolo et al., 2024)*. Necropsy reports of seven birds in Germany that tested positive for UMAV, but negative for West Nile virus, Usutu virus and hepatitis E virus, had enlarged spleens *(Santos et al., 2021)*. In contrast, no signs of disease were reported for an UMAV-infected cocoa thrush from Brazil *(Barros et al., 2024)*. Controlled *in vivo* infection studies with UMAV in birds and other vertebrate hosts could provide critical information on the pathogenicity of the virus, as published experimental infection data appear to be limited to the related Netivot virus *(Tesh et al., 1986)*. The CDC Arbovirus Catalog, a registry set up in the late 1950s to document arboviruses, reports infection studies with the original UMAV isolate as well as Minnal and Llano Seco virus, although detailed information on the experimental procedures, sample sizes, and outcomes is lacking *(Centers for Disease Control and Prevention).* For UMAV, no signs of infection were observed after injection into different rodent models, including five blind intracerebral passages in suckling mice and hamsters *(Centers for Disease Control and Prevention)*. Viremia was observed after the injection of one- to two-day-old chickens, without any signs of disease. Curiously, while Netivot was not pathogenic to newborn mice and chicken embryos *(Tesh et al., 1986)*, Minnal and Llano seco virus caused disease and death in these models *(Centers for Disease Control and Prevention).* Therefore, additional controlled *in vivo* infection studies using multiple UMAV isolates, as well as more extensive investigations of UMAV-associated disease and mortality in birds are needed to better assess the impact of the virus on vertebrate hosts.

Our results highlight the value of complementing targeted arbovirus surveillance with unbiased culture-based approaches using mosquito cells. Such methods facilitate the detection of viruses beyond well-studied arboviral genera such as orthoflaviviruses and alphaviruses, including viruses that replicate inefficiently in commonly used mammalian cell culture systems. Overall, our data indicate that UMAV may be a prevalent arbovirus in the Netherlands. Together with previous detections in Germany, these findings suggest that the virus may be widely distributed across Western Europe. Nevertheless, the ecological significance of UMAV and its potential impact on mosquitoes, birds and other vertebrate hosts remain poorly understood.

## Materials & Methods

### Virus isolation and sequencing

UMAV isolation and sequencing has been described in detail elsewhere *(van der Most et al., 2016)*. Briefly, morphologically identified female *Cx. pipiens* mosquitoes (see note on *Cx. torrentium* below) trapped in Wageningen (51.969751 lat., 5.648677 long.) and the Haarzuilens region of Utrecht (52.13453 lat., 5.00632 long.; sampling of mosquito pools from Utrecht described in *(Krol et al., 2023; Sikkema et al., 2020)*) between June and September 2020 were homogenized and pooled. The homogenate from nine pools containing 10–12 mosquitoes were cultured on *Aedes albopictus* C6/36 cells and monitored for CPE. After two or three blind medium passages, RNA was extracted from the supernatants of CPE-positive cells. Libraries for Oxford Nanopore sequencing were prepared using the PCR Barcoding Kit SQK-PBK004 (Oxford Nanopore Technologies; ONT) and sequenced on a GridION (ONT) device. Contigs were generated and identified from FASTQ files on the Genome Detective Virus Tool webpage (www.genomedetective.com/app/typingtool) in December 2021 *(Vilsker et al., 2019)*. The two mosquito pools containing UMAV, one derived from each location, additionally contained NEGV and AMV1.

### Virus stock preparation and Nanopore sequencing

C6/36 cells were grown at 27°C in Leibovitz’s L-15 medium (Invitrogen) supplemented with 10% fetal calve serum (Gibco), 50 U/ml penicillin (Gibco), 50 µg/ml streptomycin (Gibco), 2% tryptose phosphate broth (Sigma), and 1% non-essential amino acids (Gibco) (referred to as Leibovitz’s medium). Culture supernatants containing UMAV, AMV1 and NEGV were 10-fold serially diluted in quadruplicate and used to inoculate C6/36 cells grown in 96-well plates in 100 µl Leibovitz’s medium. After 7 days, supernatant from the wells inoculated with the highest dilution that still showed CPE, and up to three further dilutions, were used to re-infect C6/36 cells in 96-well plates in 100 µl Leibovitz’s medium. After 7 days, supernatant from the highest diluted wells showing CPE were used to infect C6/36 cells in 24-well plates, and cells and supernatant were harvested after three days. Cells were tested for the presence of UMAV, AMV1, and NEGV by RT-PCR. Supernatant from cells containing exclusively UMAV were used to generate UMAV stocks by inoculation of C6/36 cells in T25 flasks at an MOI of 0.01. Cells and supernatant were harvested after three days. The supernatant was passed through a 0.2 µm filter and used as virus stock. RNA was extracted from cells to verify the absence of contaminating AMV1 and NEGV by RT-PCR. The viral stock titer was determined using end-point dilution assays with eight replicates on C6/36 cells, with the final read-out at 6 days post-infection. The UMAV stock from Wageningen was determined to have a titer of 3.16 x 10^9^ TCID_50_/ml (Reed & Muench method) and designated as Umatillavirus-Culex pipiens-Wageningen-2020 (in short: UMAV_WG2020). The UMAV isolate from Utrecht was designated Umatillavirus-Culex pipiens-Utrecht-2020 (in short: UMAV_UT2020).

Following RNA extraction from the UMAV_WG2020 virus stock using the High Pure Viral Nucleic Acid Kit (Roche), cDNA synthesis and random amplification was performed using sequence-independent single-primer amplification *(Greninger et al., 2015)*. Libraries were prepared using the Native Barcoding Kit v14 (ONT), sequenced on a PromethION device (ONT) and basecalled using the super-accurate model on Dorado 7.6.7 (ONT). Sequencing reads were processed with fastp v0.20.1 (https://github.com/OpenGene/fastp), followed by taxonomic classification with KRAKEN2 (https://github.com/DerrickWood/kraken2). Consensus sequences were generated using MiniMap2 v2.28 (https://github.com/lh3/minimap2). Sequences have been deposited on GenBank under accession codes PX310645–PX310654.

### Transmission electron microscopy

Five µl of the UMAV_WG2020 stock was added to a discharged formvar/carbon coated 300 mesh copper grid and incubated for 2 min at room temperature. Samples were washed once with 5 µl Milli-Q water and negatively stained with 2% uranyl acetate for 30 sec at room temperature. Samples were air-dried prior to imaging using the JEOL JEM1400 microscope.

### Surveillance of mosquitoes, live birds and dead birds

Mosquito trapping was set up in 2020 in coordination with established live bird surveillance efforts as part of broader investigation within the One Health Pact project into arbovirus circulation in the Netherlands. Sampling of mosquitoes and live birds have been described previously *(Krol et al., 2023; Sikkema et al., 2020)*. Briefly, mosquitoes were trapped using fermenting sugar-baited BG-pro traps and morphologically identified as *Cx. pipiens*/*torrentium*. Based on past research efforts with CO_2_-baited traps in the Netherlands that distinguished between *Cx. pipiens* and *Cx. torrentium (Blom et al., 2024; Vogels et al., 2016; Vogels et al., 2015)*, the vast majority of these mosquitoes are expected to be *Cx. pipiens s.s.* and are referred to *Cx. pipiens* in the text. Individuals from the same location and week were pooled (1–10 mosquitoes per pool), homogenized, and stored at -80°C. Cloaca and throat swabs (throat swabs only for larger birds) were taken from live free-ranging birds randomly captured using mist nets and stored in DMEM medium at -80°C. Birds were captured and sampled by trained volunteer ornithologists, under ethical permits AVD801002015342 and AVD80100202114410 issued to NIOO-KNAW. These samples have previously been tested for West Nile virus (WNV) and Usutu virus (USUV) using RT-qPCR assays *(Münger et al., 2025)*. Wild birds reported dead and submitted by citizens to the Dutch Wildlife Health Centre during summer and autumn of 2020 were autopsied and the livers were tested for UMAV RNA. Other tissues (mostly brain tissue) of these birds have previously been tested for WNV and USUV (Supplementary Table S5) *(Münger et al., 2025)*.

### RNA isolation

RNA was extracted from 100 µl mosquito homogenate, 100 µl bird swab medium, or < 25 mg bird liver. Nucleic acids were extracted from bird livers using the spin-column protocol of the Blood & Tissue kit (Qiagen). Mosquito samples (wild-caught and cell culture) and bird swabs were lysed with 900 µl TRI Reagent (Sigma-Aldrich) or TRIzol LS (Thermo Fisher Scientific), respectively, followed by the addition of 200–240 µl chloroform and 10 min incubation on ice. Samples were centrifuged at 16,000 *g* for 15 min at 4°C, followed by aqueous phase collection. RNA was precipitated overnight at -20°C with 500–600 µl isopropanol, including 15 µg glycogen for bird swab samples and mosquito pools with fewer than three mosquitoes. Samples were centrifuged for 20 min at 16,000 *g* at 4°C and RNA pellets were washed twice with 70–80% ethanol. Ethanol was completely removed, and pellets were dissolved in Milli-Q water by incubation at 55 °C for 5 min. RNA concentration and quality were determined using a NanoDrop ND-1000 spectrophotometer.

### RT-PCR and Sanger sequencing

For cDNA synthesis, RNA input ranged from 70 ng to 1 µg for mosquito pools, from 50 to 200 ng for bird swabs, 2 µl of RNA out of a total volume of 50 µl for bird liver samples. cDNA from bird swab and mosquito RNA was produced with random hexamers using the standard protocol of the TaqMan reverse transcription kit (Applied Biosystems). cDNA from bird liver material was produced in a 15 µl reaction with the UMAV_1 primer set using 4U avian myeloblastosis virus RT (Promega), incubating for 60 min at 42°C and 5 min at 95°C. cDNA was diluted five times in Milli-Q water and 5 µl was used as input for PCR using the GoTaq Flexi kit (Promega) in a volume of 20 µl, using the green GoTaq Flexi buffer. PCR reactions were run on a Bio-Rad T-100 Thermal Cycler with cycle conditions: 5 min 95°C, 35 cycles of 30 sec 95°C, 30 sec 55°C, 30 sec 72°C, followed by a final extension step of 5 min 72°. Five µl of each PCR product was subjected to electrophoresis on a 2% agarose gel at 120V for 45–60 min. Primer sequences are provided in Supplementary Table S3. The UMAV_NL primer set was designed on the RdRP sequence of the initial UMAV-positive culture from Wageningen and used to confirm the presence of UMAV in cultured mosquito pools. All UMAV screenings were performed using the UMAV_fw1 and UMAV_rv1 primer set. UMAV primer sets were designed to amplify all GenBank-deposited UMAV RdRP sequences (May 2023), selecting regions with mismatches in closely related mosquito-borne orbiviruses (NC_007748, NC_007656, KC432629, NC_038568, MZ358859). Either or both RPL5 (Ribosomal Protein L5; housekeeping gene) primer sets were used to confirm sufficient cDNA quality from mosquito pools, and pools from which neither RPL5 nor UMAV could be amplified, were excluded from the analysis (Supplementary Table S2). PCRs for confirmation of the UMAV-positive house sparrow sample included a positive control (dilutions of the UMAV_WG2020 stock) and two negative controls, Milli-Q water and PBS, processed alongside the bird-swab samples and subjected to the same RNA isolation and cDNA synthesis procedures. PCR products were purified using the Nucleospin Gel & PCR clean-up kit (Macherey-Nagel) using the manufacturer’s instructions and Sanger sequenced.

### Phylogenetic analysis

Orbivirus and UMAV coding sequences and metadata were obtained from the NCBI Virus resource (www.ncbi.nlm.nih.gov/labs/virus/vssi/#/). The codons of nucleotide sequences were aligned with Muscle using Mega11 *(Tamura et al., 2021)* and translated to amino acid sequences for the Orbivirus VP1 tree. For all phylogenetic trees, incomplete sequences were included as long as the alignment would retain >95% of the total alignment length (Supplementary Table S1). Alignments were visually inspected and clear regions of misalignment or codons with deleterious bases were disregarded for analysis. From the house sparrow sample from Lelystad, we obtained two non-overlapping VP1 nucleotide sequences of 351 bp and 181 bp, which were concatenated to generate a 532 bp VP1 fragment. Based on the positions covered by this fragment in the full-length VP1 nucleotide alignment, the corresponding 532 bp fragments were extracted from other UMAV sequences for phylogenetic analysis. The nucleotide or amino acid substitution model with the lowest Bayesian Information Criterion was chosen to construct maximum likelihood trees with 500 bootstraps using all sites in Mega11. The following models were used: LG+G5+I (VP1 aa orbivirus), T92+G5+I (VP1/NS1 nt), T92+ I (VP7/VP1-532 bp concatemer), TN92+G5+I (VP2/NS1), HKY+G5 (VP6), HKY+G5+I (NS3), GTR+G5+I (VP3/VP4/VP5). For all phylogenetic trees, additional trees were run with different substitution models, resulting in similar tree topologies. Percentage identity matrices based on the nucleotide or protein alignments were calculated on the EMBL-EBI website (https://www.ebi.ac.uk/jdispatcher/phylogeny/simple_phylogeny) using the ClustalW2 package *(Madeira et al., 2024)*.

### Prevalence and MIR calculation

Estimated UMAV prevalence and 2-log likelihood bounds were inferred from its presence or absence across pools of varying sizes using maximum likelihood, under a model of pooled Bernoulli trials *(Speybroeck et al., 2012; Webster et al., 2015)*. The minimum infection rate was defined as the number of positive pools divided by the total number of tested mosquitoes times one thousand.

## Acknowledgements

We thank members of the Radboud UMC Virology lab and the One Health PACT consortium for discussions and Darren Obbard and John Welch for writing the original function for calculating prevalence from maximum likelihood. We thank the volunteer bird ringers for collecting wild bird samples and for assisting in mosquito trapping, the general public for reporting the mortality of wild birds, the staff of the Dutch Wildlife Health Center for performing the necropsies and collecting samples, and John van Maanen and Mohamed Jamai for technical assistance.

## Data availability

The data underlying this article are available in the article and in its online supplementary material. Newly generated viral sequences have been deposited in GenBank under accession numbers PX310645–PX310654.

