## Supplementary Figures for "First evidence for Umatilla virus circulation in the Netherlands"

* **Corresponding author:** ronald.vanrij@radboudumc.nl


**This PDF file includes:**

Figures S1 to S4

**Provided separately:**

**Table S1.** Percentage identity matrices of publicly available UMAV sequences compared with the UMAV_WG2020 isolate across all genome segments.

**Table S2.** Metadata of mosquito pools screened for UMAV RNA.

**Table S3.** PCR primer sequences.

**Table S4.** Metadata of live bird swabs screened for UMAV RNA.

**Table S5.** Metadata of dead bird livers screened for UMAV RNA.

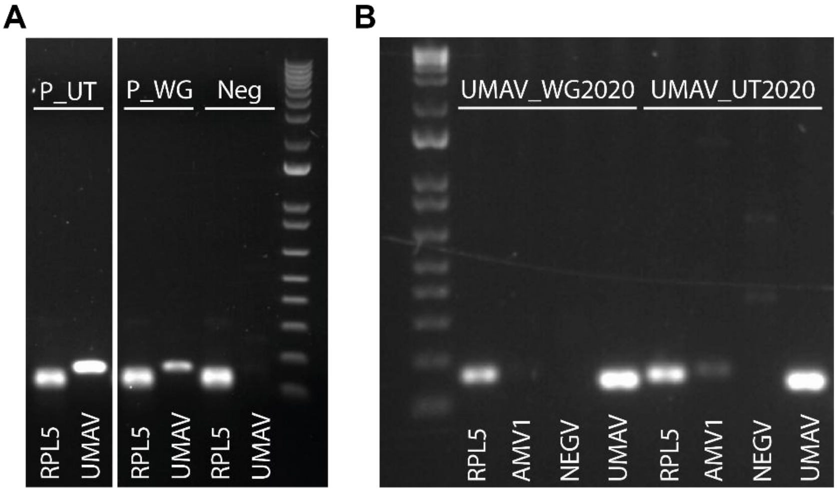


**Supplementary Figure S1: Verification of UMAV presence in mosquito pools and assessment of UMAV stock purity. A)** The presence of UMAV was assessed by RT-PCR in the homogenates of the mosquito pools from Utrecht (P_UT) and Wageningen (P_WG) from which UMAV was isolated. Negative control (neg) refers to a mosquito pool from which UMAV was not isolated. **B)** The presence of alphamesonivirus 1 (AMV1), Negev virus (NEGV) and UMAV in C6/36 cells infected with the UMAV_WG2020 and UMAV_UT2020 virus stocks was assessed by RT-PCR. PCR products were analyzed on an ethidium bromide-stained agarose gel.

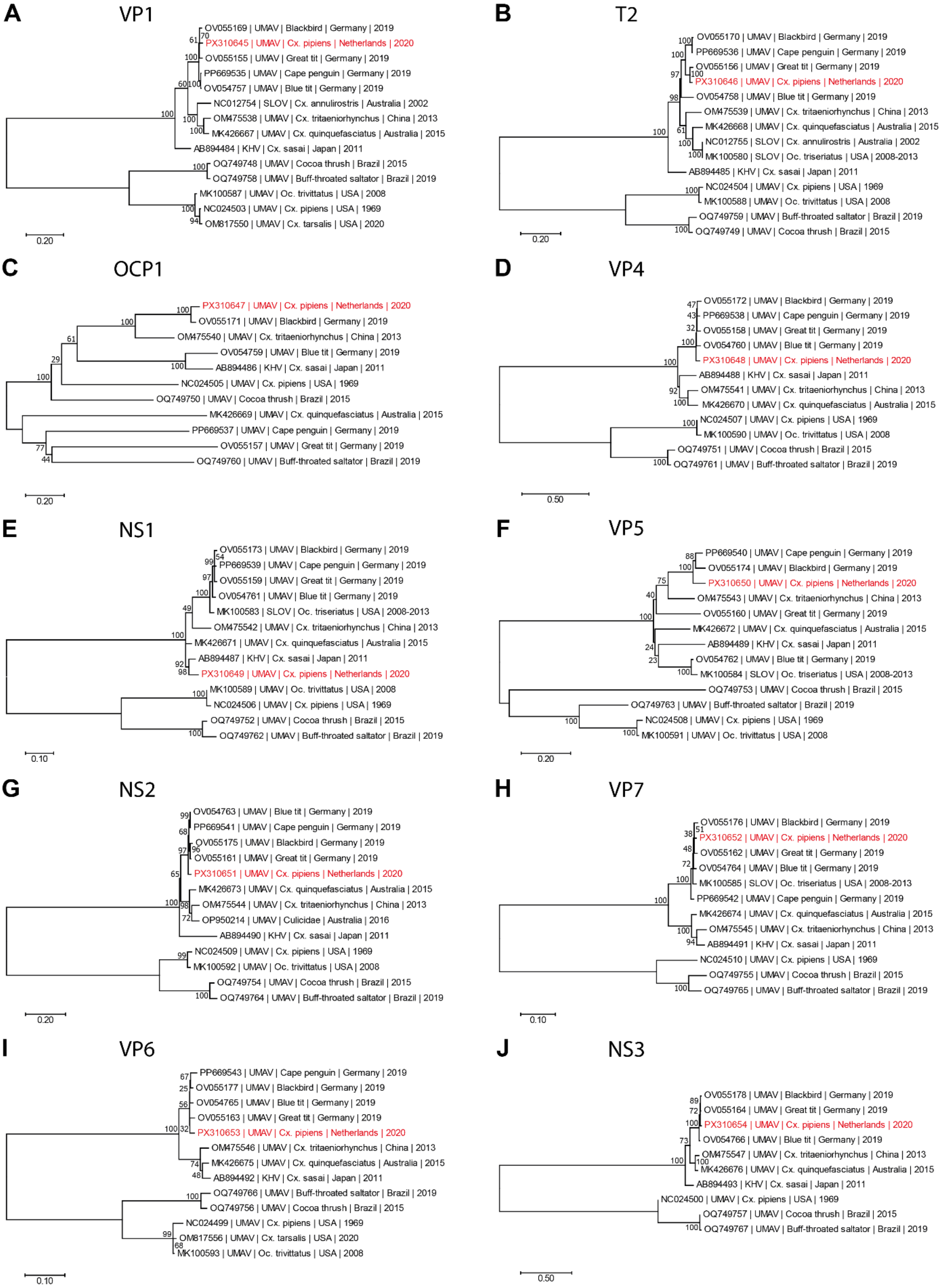


**Supplementary Figure S2**: **Phylogenetic analyses of the ten UMAV genome segments**. **A–J)** Maximum likelihood trees of the nucleotide sequences of the ten major proteins encoded on UMAV segments. The UMAV sequences described in this study is indicated in red font. Numbers indicate bootstrap support values based on 500 repetitions and the scale bars indicate the number of substitutions per site for the branch lengths. The VP1 and NS1 nucleotide trees are identical to those shown in Figure 1C–D and are shown here for comparison. Cx, *Culex*; Oc, *Ochlerotatus*.

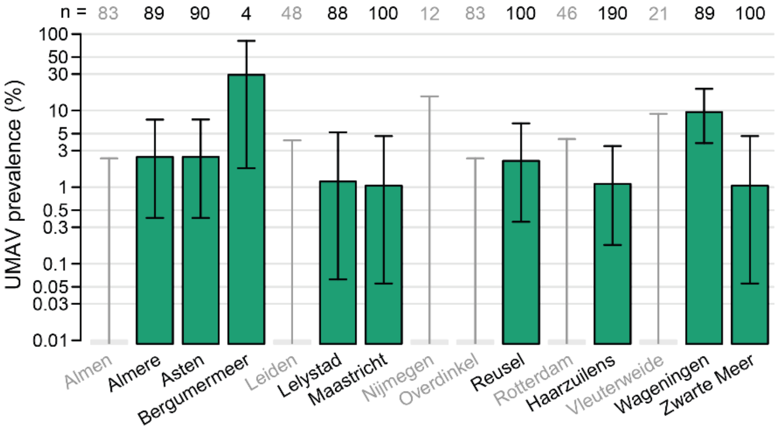


**Supplementary Figure S3: UMAV prevalence estimates across the Netherlands.** Virus prevalence across mosquito sampling sites was estimated using maximum likelihood based on RT-PCR screening of *Cx. pipiens* pools of various sizes. Estimated prevalence is displayed on a $\log_{10}$ scale. Error bars indicate 2-log likelihood upper and lower bounds. The total number of mosquitoes across tested pools is indicated at the top. Gray font indicates sampling sites in which the virus was not detected.

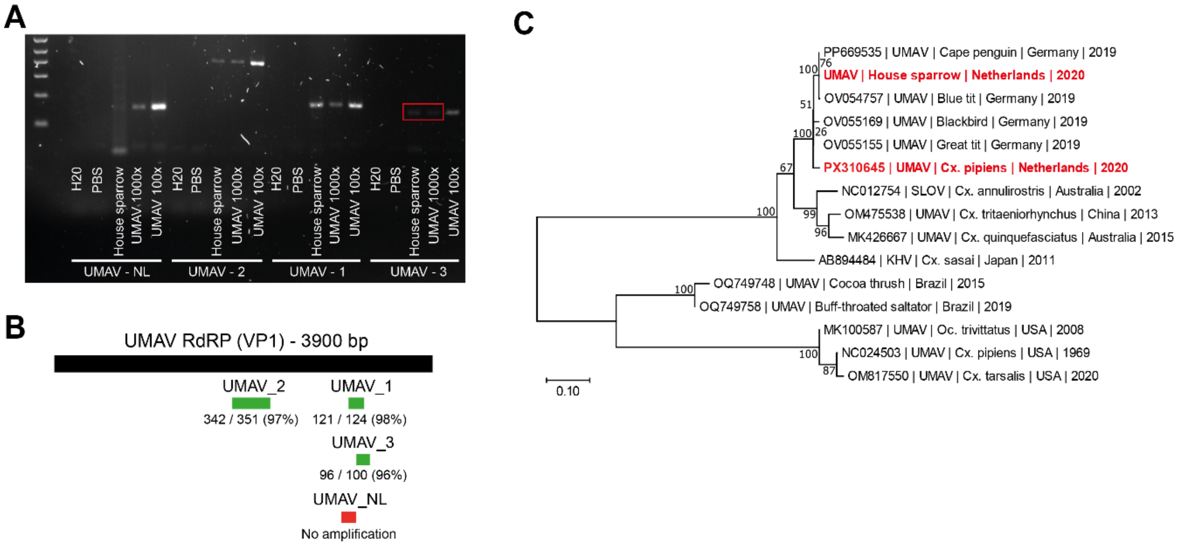


**Supplementary Figure S4. Validation of UMAV infection of a live house sparrow. A)** The presence of UMAV was assessed by RT-PCR using four primer sets (UMAV-NL, UMAV1–3) on cDNA obtained from a house sparrow sampled in Lelystad in 2020. $H_2O$ and a PBS sample processed alongside the bird sample during RNA isolation and cDNA synthesis were used as negative controls. The UMAV_WG2020 stock (100 or 1000 times diluted in PBS) was used as a positive control. The red rectangle highlights faint bands for the house sparrow sample and the 1000x diluted positive control. PCR products were analyzed on an ethidium bromide-stained agarose gel. **B)** Relative position of the VP1 primer sets used to detect UMAV in the house sparrow swab. Rectangles reflect the sizes of the PCR products. Numbers indicate the proportion and percentage identical nucleotides in the house sparrow sequence compared to the corresponding UMAV_WG2020 sequence, excluding primer-covered positions. Successful PCR amplification is indicated as green rectangles, absence of a PCR product as a red rectangle. **C)** Maximum likelihood phylogenetic tree of UMAV VP1 nucleotide sequences corresponding to the 532 bp concatenated sequence of the house sparrow PCR products. The UMAV sequences described in this study are indicated in red font. Numbers indicate bootstrap support values based on 500 repetitions and the scale bar indicates the number of substitutions per site for the branch lengths. Cx, *Culex*; Oc. *Ochlerotatus.*
